# The allometry of ground reaction forces in *Atta vollenweideri* leaf-cutter ants

**DOI:** 10.64898/2026.11.25.769366

**Authors:** Toshihiro Shiratori, Melissa Tan, Xinyang Wang, Hidetoshi Takahashi, David Labonte

## Abstract

As animals get larger, their weight increases faster than the cross-sectional area of geometrically similar muscles. How, then, do the forces exerted by individual legs change with body size to keep up with this demand? We measured three-dimensional ground reaction forces exerted by individual legs of freely walking leaf-cutter ants (*Atta vollenweideri*), sampling workers across a fivefold range in body mass. Forelegs exerted the largest peak vertical and propulsive forces, whereas midlegs exerted the largest braking forces. Vertical force further increased most steeply in the midlegs, so that the midleg peak approached the foreleg peak in larger workers. Across 49 insect and vertebrate species spanning nine orders of magnitude in body mass, peak vertical force, adjusted for limb number and accounting for phylogeny, increased almost in direct proportion to mass. Although these species differ vastly in phylogenetic history, body size, and leg number, peak force thus keeps pace with body weight, permitting locomotion at similar duty factors. We suggest that in-series elasticity can help explain how peak forces in dynamic contractions can scale this steeply across many decades, even in geometrically similar animals.

## Introduction

During terrestrial locomotion, animals exert forces against the ground to support their weight, accelerate, brake, turn and maintain mediolateral stability. These ground reaction forces (GRFs) thus link limb function to whole-body movement. A classic challenge for GRFs arises due to the differential scaling of body volumes and body areas. Body weight scales with volume, but a muscle’s maximum isometric force scales with its physiological cross-sectional area. Under geometric similarity, corresponding body and muscle dimensions increase in the same proportion. Assuming size-independent muscle stress, peak isometric muscle force per unit body mass should therefore scale as *M*^−1/3^, where *M* is body mass [1], [2]. This difference in scaling has long been thought to constrain locomotor performance [2], [3].

Larger mammals appear to meet this challenge in part by adopting a more upright limb posture, which brings the line of action of the GRF closer to joint centres, and thus reduces the muscle force needed to support a given load [3]. Monitor lizards, by contrast, retain a broadly similar limb posture across sizes, but larger species walk with systematically increased duty factors [4]. In insects, GRFs remain technically difficult to measure, due to their small magnitude. Single-leg recordings in cockroaches, stick insects and wood ants have revealed how forelegs, midlegs and hindlegs contribute to braking, propulsion, weight support and lateral stability [5], [6], [7]. But each of these studies spans a limited body-size range, leaving open whether larger insects generate proportionally larger forces on each leg or redistribute force among their legs.

Leaf-cutter ants offer an attractive opportunity to assess the allometry of GRFs within a single species. Adult workers differ markedly in mass [8], allowing us to compare animals of different sizes but at the same developmental stage, with similar ecology, and without confounding effects of ancestry. Using a novel miniature optical force plate [9], we measured peak forces in freely walking *Atta vollenweideri* workers across a fivefold mass range. We first asked whether braking, propulsive, mediolateral and vertical forces scale alike across the three leg pairs. We then compared peak vertical forces across insects and vertebrates to inspect whether their scaling follows a shared pattern across animals that differ enormously in size, phylogenetic history, and limb number.

## Materials and methods

### Study animals

All workers were extracted from a mature laboratory colony of *Atta vollenweideri* (Forel, 1893) collected in Uruguay in 2014. The colony was maintained at 25 °C and 60% relative humidity on a 12 h light/12 h dark cycle (FitoClima 12.000 PH, Aralab, Rio de Mouro, Portugal), with bramble, kibbled maize and water provided *ad libitum*. We sampled workers spanning roughly the size range of active foragers, each weighed to the nearest 0.1 mg (6.8–34.8 mg, Explorer Analytical EX124, OHAUS Corp., Parsippany, NJ, USA).

### Ground reaction force measurements

Ants were allowed to walk freely across a level walkway incorporating a custom-built force plate (Fig. 1a,b). The plate uses the sampling moiré method [9], [10] with prism-based imaging [11], and is supported by a planar spring. As the plate deflects under load, a camera records shifts of a grid on its underside from two viewing angles (Fig. 1c,d). An in-plane load shifts the two grid images in the same direction, whereas a vertical load shifts them in opposite directions (Fig. 1e). We converted these grid shifts into three force components using a calibration matrix determined from known loads applied along each sensor axis [9]. The zero-load noise (1*σ*) was 0.90, 0.79 and 0.22 µN for *F*_*x*_, *F*_*y*_ and *F*_*z*_, respectively. The resonant frequency was 82 Hz. Contact position introduced a maximum error of 1.9% in vertical force measurements, and the maximum cosine similarity between axes was 0.07, indicating minimal dependence on the location of force application as well as negligible cross-talk.

**Figure 1.**
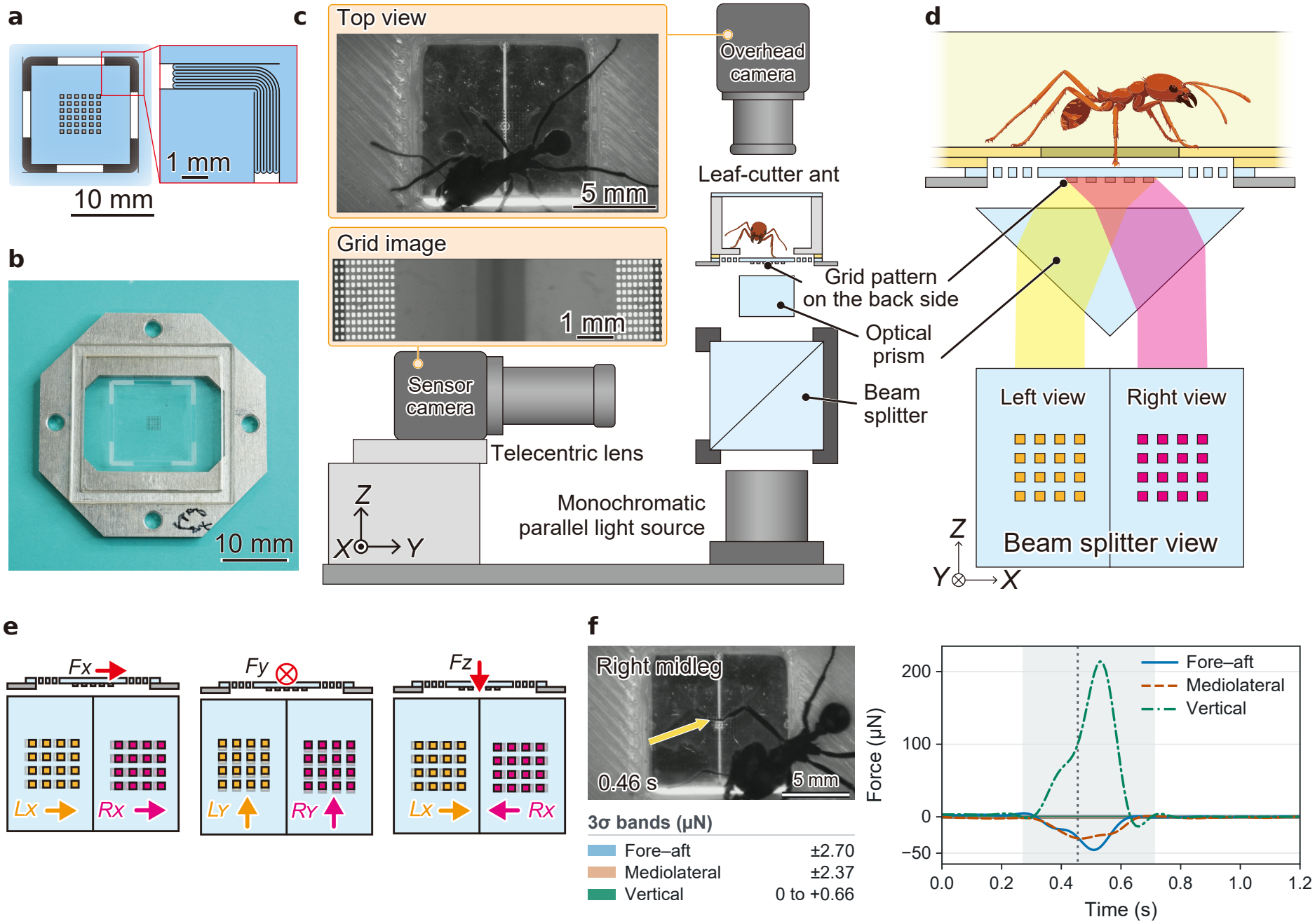
Measuring the ground reaction force of a single ant leg. (a,b) Design and photograph of the spring-supported plate. (c) An overhead camera identifies the leg in contact while a second camera images the grid beneath the plate through a beam splitter. (d) The prism provides two views of the same grid. (e) The arrows show how the grid images shift under loads along each of the three sensor axes. (f) The yellow arrow marks the right midleg of a 29.9 mg worker. Grey shading marks the contact interval, and the dotted vertical line marks the video frame shown (0.46 s). The coloured bands near zero show the 3*σ* thresholds used to screen peaks in each force component. In this illustrative recording, vertical force peaked at 214 µN. In (f), positive fore–aft, mediolateral and vertical forces indicate propulsion, force directed away from the body midline, and upward force, respectively.

An acrylic cover kept workers on the walkway, which contained one of two platforms. The platform for larger workers was 17 mm wide with a 10 mm *×*10 mm opening; that for smaller workers was 11 mm wide with a 5 mm*×* 5 mm opening. Both platforms were 22 mm high internally and had a floor opening aligned with the plate, with a 1 mm gap between the walking surface and the plate. An overhead camera (Blackfly S BFS-U3-31S4C, FLIR) recorded the workers, and a second camera (Blackfly S BFS-U3-51S5C, FLIR) recorded the sensor grid. Their respective frame rates were approximately 50 and 100 fps in 64 recordings and 38.5 and 77 fps in the five recordings of the 14.7 mg worker. We reconstructed time from grid-frame indices and each recording’s frame rate. We applied a fourth-order Butterworth low-pass filter with a 7 Hz cut-off to each force component, filtering forward and backward at the recording’s native rate without resampling.

Because the sensor measures relative displacement, we identified stable, unloaded intervals in the video and subtracted the median filtered force on each axis during the corresponding interval to define zero force. We aligned video time with force time by matching foot touchdown or lift-off in the video to the corresponding rise or fall in vertical force. In 60 of 69 recordings, two matched events determined both the relative rate of the two time axes and the time offset. In seven recordings, one matched event determined the offset, with the time scale fixed at one. Of the remaining two recordings, one used a manually specified scale and offset and one retained the original time alignment. We report forces acting on the ant, with upward GRFs taken as positive (Fig. 1f).

### Data selection and statistical analyses

Foot contacts with the plate were annotated frame by frame. Head and body-centre positions at touchdown and lift-off were used to estimate the change in body-axis angle. To focus on forward walking, we excluded contacts if the body was not visible at touchdown or lift-off, if the body-axis angle changed by more than 15°, or if walking direction was inconsistent. We also excluded contacts if other feet touched the plate for at least half the contact time. For the remaining contacts, we searched for peaks that occurred while only the focal leg was on the plate. After these exclusions, 167 of 210 annotated contacts from 14 workers remained.

For each retained contact, we resolved the horizontal forces along and perpendicular to the direction of body-centre displacement. Braking peaks were expressed as positive magnitudes, and the mediolateral peak was the largest absolute force perpendicular to the direction of travel. We excluded peaks at or below three times the zero-load noise (3*σ*) for each component. The vertical threshold was thus 0.66 µN, but the horizontal thresholds depended on walking direction because the two horizontal sensor axes had different noise levels. We propagated the two sensor-axis noise variances into the fore–aft and mediolateral directions, assuming zero covariance.

Screening yielded 116 propulsive, 106 braking, 160 mediolateral and 167 vertical peaks. Braking peaks came from 12 workers and peaks for the other components from all 14; each contact contributed at most one peak per component. For each component, we fitted a linear mixed-effects model to log_10_-transformed peak force with log_10_ body mass, leg identity and walking speed as fixed effects and a random intercept for worker (statsmodels 0.14.0, Python 3.11.7). We centred speed on each worker’s mean across its retained contacts, before screening individual components. The speed coefficient therefore describes faster and slower steps by the same worker. Walking speed was calculated as body-centre displacement between the first and last annotated frames of each contact divided by the elapsed time on the synchronised force clock. Mean speed during individual foot contacts ranged from 2.4 to 51.1 mm s^−1^. Mean speed per worker showed no detectable association with body mass (log–log slope 0.14, 95% confidence interval (CI) [−0.20, 0.47], *p* = 0.39, Fig. S1).

To test whether force scaling differed among legs, we compared maximum-likelihood models with and without a body-mass*×* leg interaction (likelihood-ratio test). If the interaction was unsupported, we tested the leg main effect in the common-slope model. We then refitted each retained model by restricted maximum likelihood to estimate its coefficients and their 95% CIs. At each worker’s mean speed, the force–mass relationship then takes the form:

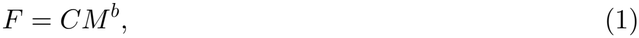

where *F* is peak force, *M* is body mass, *C* is the scaling coefficient and *b* is the scaling exponent.

To place our results into a comparative context, we compiled single-limb peak vertical forces during terrestrial locomotion for 49 species (14 mammals [12], [13], [14], [15], [16], [17], [18], [19], [20], [21], [22], 12 birds [14], 18 lizards [4], [23], four insect species from the literature [5], [6], [7], [24] and *A. vollenweideri* from this study), spanning approximately 2 mg to 2 t in body mass (see supplementary data for provenance).

Two further decisions were necessary to implement a comparative analysis across different limb numbers and body sizes. First, limb number differs among taxa, and single-limb forces must thus be scaled to be comparable. In typical symmetrical gaits, body support is provided by alternating limb sets comprising one leg in bipeds, two in quadrupeds and three in hexapods, and the resulting centre-of-mass dynamics and GRFs can be approximated by a spring–mass monopod [25]. Informed by this classic result, we defined an effective-biped force:

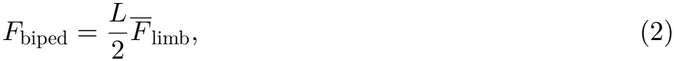

where *L* is the number of locomotor limbs and 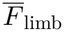 is their mean peak force. Thus, *F*_biped_ corresponds to the sum of representative limb peaks within one alternating support set, rather than a simultaneous whole-body peak. For *Atta*, we first averaged body mass and peak vertical force within each leg category, then weighted the three category means equally so that categories with more recorded contacts did not contribute more to the species means. Each species therefore contributed one force–mass pair.

Second, peak forces vary with speed, which in turn plausibly varies with size—so at which speed should forces be compared? The choice of an “equivalent” speed is not obvious and arguably controversial [26], [27]. Fortuitously, the large body mass range in our sample considerably reduces the uncertainty in the scaling exponent associated with speed variation, and we thus pooled data across speeds. The worst-case bias occurs when all species above the mean log mass occupy one extreme of the speed-related force range and all species below it occupy the other. Assuming that multiplicative speed effects across the sampled observations span no more than a factor *K*, the slope of the OLS-regression changes by no more than |Δ*b*|_max_ = 0.086 ln *K* (see SI). Taking *K* = 4, a conservative benchmark encompassing the magnitude of speed-related GRF variation reported for humans, birds and some quadrupeds [4], [14], [28], gives |Δ*b*|_max_ = 0.12 as the worst-case bias.

Finally, to account for phylogenetic dependence, we obtained a dated phylogeny from TimeTree 6 (retrieved 9 October 2026) [29], retaining unresolved polytomies and using two congeneric proxies and three higher-taxon representatives where species-level estimates were unavailable (SI). We fitted:

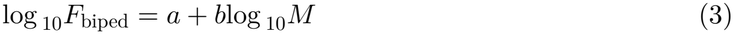

by phylogenetic generalised least squares in Python 3.11.7, with force in newtons and mass in kilograms. We estimated Pagel’s *λ* (0–1) by maximum likelihood. This parameter scales the residual covariance between species [30]. We calculated 95% confidence intervals for regression coefficients conditional on fitted *λ*, and a profile-likelihood interval for *λ*.

## Results

All four peak force components increased significantly with body mass (Fig. 2, Table 1). The three horizontal components differed significantly among legs in magnitude, with no detectable leg differences in their scaling exponents (Table 1). At 10 mg and each worker’s mean speed, the model predicted propulsive peaks of 15.6, 10.2 and 8.7 µN for forelegs, midlegs and hindlegs, respectively. Braking peaks were largest in the midlegs (14.0 µN, compared with 9.8 µN in the forelegs and 6.8 µN in the hindlegs); mediolateral peaks, in turn, were smallest in the hindlegs (6.5 µN, compared with 9.5 and 10.4 µN in the forelegs and midlegs).

**Table 1.** Scaling of peak ground reaction forces in *Atta vollenweideri*. *F*_10_ is the model prediction for a 10 mg worker walking at its mean speed, and *b* is the mass-scaling exponent. Brackets give 95% CIs. *p*_leg_ and *p*_int_ are likelihood-ratio test probabilities for the leg effect under a common slope and the body-mass *×* leg interaction, respectively. Common slopes and omnibus tests are shown once per component.

| Force | Leg | *F*<sub>10</sub> (µN) | *b* | *p*<sub>leg</sub> | *p*<sub>int</sub> |
|---|---|---|---|---|---|
| Propulsive | Fore | 15.6 [9.9, 24.5] | 0.71 [0.07, 1.35] | 0.008 | 0.631 |
|  | Mid | 10.2 [6.4, 16.3] |  |  |  |
|  | Hind | 8.7 [5.3, 14.4] |  |  |  |
| Braking | Fore | 9.8 [6.6, 14.7] | 0.61 [0.09, 1.13] | 0.002 | 0.058 |
|  | Mid | 14.0 [9.2, 21.5] |  |  |  |
|  | Hind | 6.8 [4.4, 10.5] |  |  |  |
| Mediolateral | Fore | 9.5 [7.0, 12.8] | 1.12 [0.70, 1.55] | 0.007 | 0.575 |
|  | Mid | 10.4 [7.6, 14.3] |  |  |  |
|  | Hind | 6.5 [4.6, 9.3] |  |  |  |
| Vertical | Fore | 54.6 [48.1, 62.0] | 1.21 [1.02, 1.40] | — | 0.010 |
|  | Mid | 36.5 [32.0, 41.7] | 1.45 [1.25, 1.66] |  |  |
|  | Hind | 22.7 [19.6, 26.3] | 1.16 [0.92, 1.40] |  |  |

**Figure 2.**
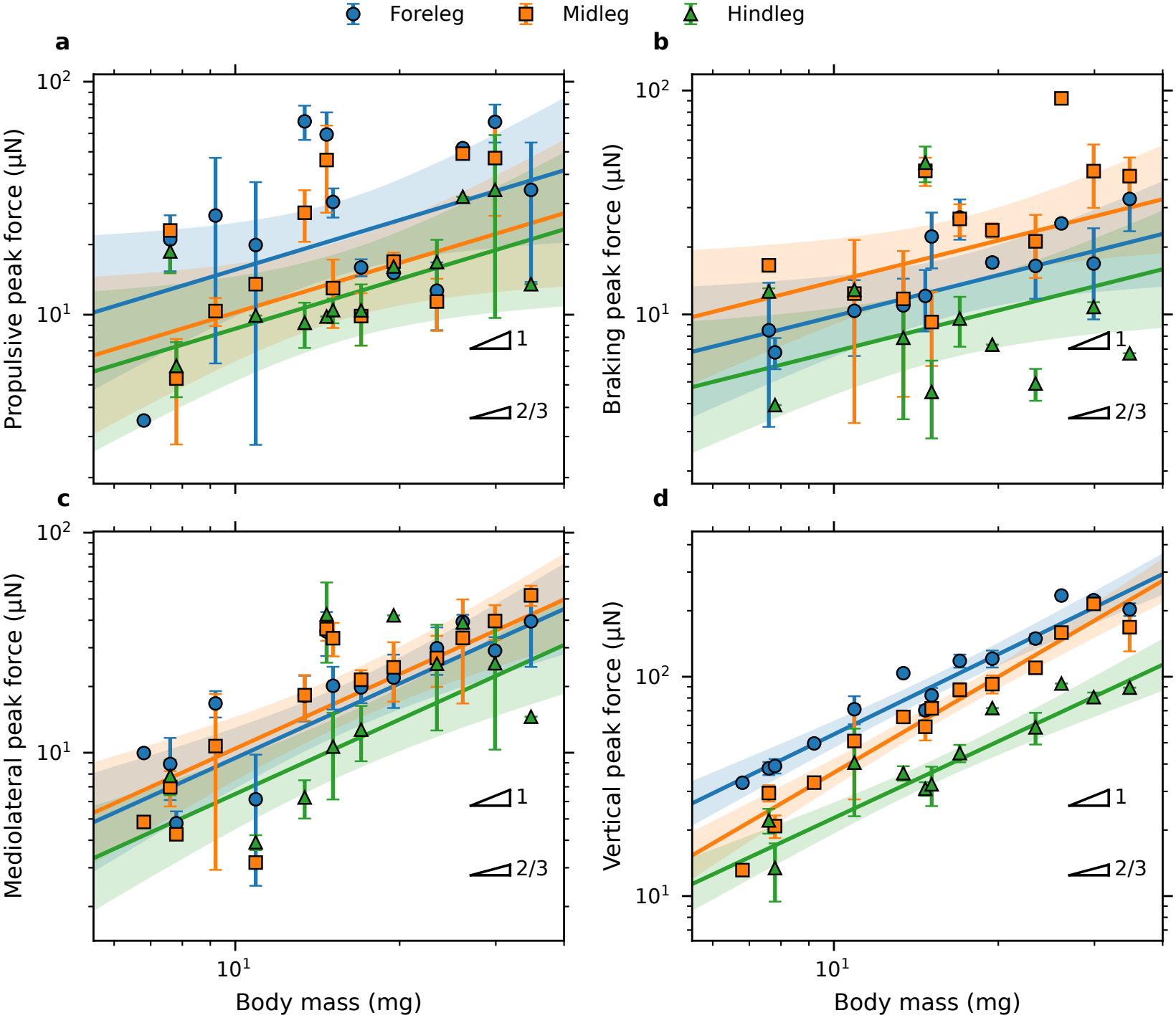
Scaling of peak (a) propulsive, (b) braking, (c) mediolateral and (d) vertical ground reaction forces in *Atta vollenweideri*. Points and error bars show the mean and standard error for each worker and leg category. Lines and shading show speed-adjusted mixed-model fits to individual contacts and their 95% CIs. Reference triangles indicate slopes of 1 and 2*/*3.

For a 10 mg worker at its mean speed, predicted vertical peaks were 54.6, 36.5 and 22.7 µN for forelegs, midlegs and hindlegs, respectively, or 2.6–5.8 times the corresponding leg’s horizontal peaks. Vertical force was the only component whose scaling exponent differed detectably among legs (*p*_int_ = 0.010, Table 1): it grew most steeply in the midlegs. Across the sampled mass range, the predicted midleg peak rose from 61% to 90% of the foreleg peak and from 1.4 to 2.3 times the hindleg peak. The scaling exponent exceeded two-thirds for mediolateral and vertical forces in all three legs (95% CIs, Table 1); foreleg and midleg vertical scaling exponents even exceeded unity. For propulsion and braking, confidence intervals included both two-thirds and one (Fig. 2, Table 1).

Across 49 pedestrian species, effective-biped peak vertical force increased approximately in direct proportion to body mass (Fig. 3; *b* = 0.98, 95% CI [0.95; 1.01], *p* (*b* = 1) = 0.15), with no evidence for significant residual phylogenetic signal (*λ* = 0.30, 95% CI [0; 0.78]). At a reference mass of 1 kg, fitted peak force corresponded to 1.40 times body weight (95% CI [1.03; 1.91]).

**Figure 3.**
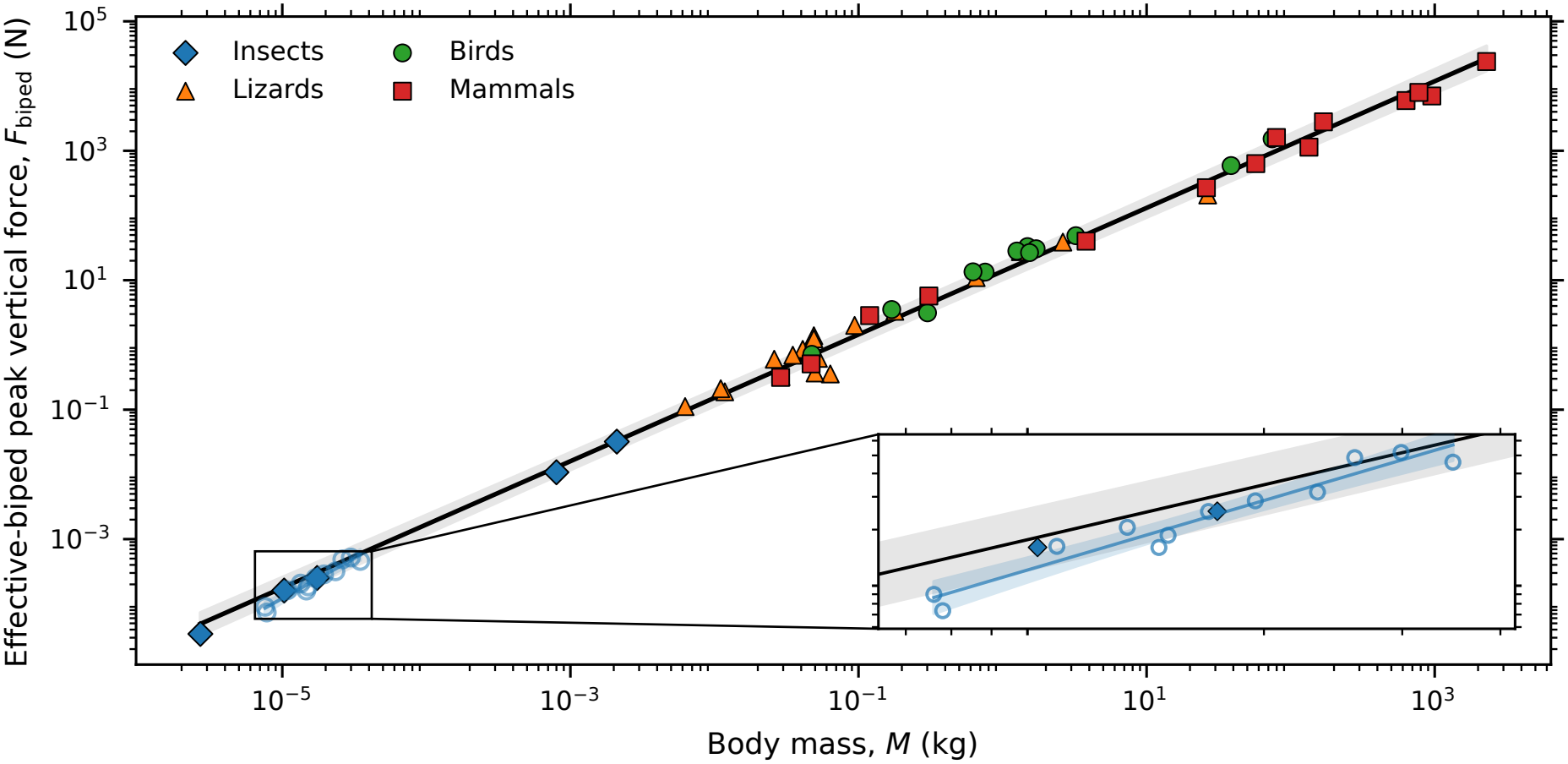
Scaling of effective-biped peak vertical force across 49 terrestrial species (filled symbols). The black line is the PGLS fit, and the inset enlarges the mass range of *Atta vollenweideri* workers. Open circles denote the 12 workers with vertical peaks from all three leg pairs, and the blue line is their descriptive OLS fit. Shading denotes 95% CIs.

## Discussion

GRFs link whole-body dynamics and limb function, yet how these forces—and their distribution among limbs—change with body size remains poorly resolved in insects. Here, we used novel sensor technology to measure peak GRF components for fore-, mid- and hindlegs across *Atta vollenweideri* leaf-cutter ant workers spanning a fivefold range in body mass.

### Leg function and its variation with worker size

Peak vertical and propulsive forces differed among legs, with forelegs generating the largest peaks. This functional specialisation is paralleled by anatomical differentiation: formicid forelegs have a monocondylic coxa–trochanter articulation, with the trochanteral base enclosed by the coxa, as well as distinct coxal rotators [31], [32]. Whether these specialisations are functionally relevant for the force differences observed here remains to be demonstrated.

A leg-specific distribution of GRFs is widespread in insects, but its pattern varies markedly: cockroach forelegs brake and hindlegs propel [5], whereas leg roles in stick insects depend on walking conditions [6], [33]. In *Formica*, both fore- and hindlegs contribute substantially to propulsion [7], [34]. In *Atta*, braking peaks were largest in the midlegs, and mediolateral peaks smallest in the hindlegs. Vertical loading appears evenly distributed among legs in cockroaches and wood ants [5], [7], [34]; the anterior bias in *Atta* may reflect the workers’ large heads, whose mandible closer muscles can account for about 15% of body mass in large workers [8].

### Positive allometry of peak forces is widespread, and can emerge despite geometric similarity

Mediolateral and vertical peak GRFs in *Atta* increased more steeply than the *M* ^2*/*3^ prediction for geometric and physiological similarity [1]. Fore- and midleg vertical forces increased more than proportionally with body mass. Peak forces that scale approximately in proportion to body mass, and thus more steeply than *M* ^2*/*3^, have been reported across running mammals [35], during ontogeny in goats, emus and ostriches [36], [37], [38], and within camelids [15]. Positive allometry relative to *M* ^2*/*3^ has also been reported in varanid lizards [4]. Our comparative analysis suggests that this broad pattern extends to insects, and thus remains valid across almost nine orders of magnitude in body mass.

How and why peak vertical forces can and should scale so much more steeply than *M* ^2*/*3^ is not obvious. Static weight support of course demands total vertical GRFs proportional to mass, but the excess above body weight needed for upward acceleration may simply decrease with size. However, during steady, periodic locomotion, the time-averaged sum of vertical forces must balance body weight:

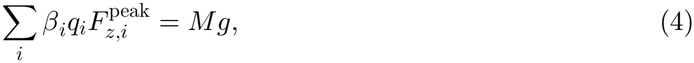

where *β*_*i*_ is leg *i*’s duty factor and *q*_*i*_ its stance-mean-to-peak vertical force ratio. Thus, if all peak vertical GRFs grew as *M* ^2*/*3^, duty factors, force-profile shapes, or both must change with size.

Two routes to increasing force capacity relative to the isogeometric prediction are commonly discussed. First, limb muscles themselves may grow with positive allometry, as suggested by early data on mammalian leg muscles [39] and more recent results in varanids [40]. However, an amniote meta-analysis found generally modest departures from geometric similarity in muscle force capacity [2]. Total muscle volume also scales approximately isometrically in pooled insect data [41], although limb-specific data remain sparse [42], [43]. Second, animals may change their posture, so leveraging the fact that the GRF is the product of muscle force and limb effective mechanical advantage (EMA). A more upright posture, as adopted by larger mammals, increases EMA and may thus buffer muscle force demands [3], [44]. Whether comparable size-dependent changes in EMA occur in insects remains unknown, and we are not aware of comparable EMA measurements in any insect (but see [45] for an estimate during static wedging in a cockroach).

Both hypotheses suggest that the musculoskeletal system departs from geometric similarity. However, a more detailed mechanical analysis, duly accounting for in-series elastic elements and the muscle force-velocity relationship, reveals that peak and average forces during dynamic contractions can grow with positive allometry—and indeed in proportion to or in excess of body mass—even if the musculoskeletal system is geometrically and physiologically similar [46], [47], [48]. Thus, it is possible, at least in principle, that animals small and large are geometrically similar, and move with size-invariant weight-specific forces, comparable duty factors, and similar GRF profiles.

Regardless of its origin, positive GRF allometry has at least one further noteworthy consequence. If critical load-bearing structures are geometrically similar, mass-scaling of GRFs implies an increase in characteristic load-bearing stress of about (10^9^)^1*/*3^ = 1000 across nine orders of magnitude in body mass, and a corresponding decline in safety factor if material strength were unchanged. This prediction is worthy of some scepticism, and contrasts with the result that locomotor bone stresses and safety factors remain comparatively similar across much of the vertebrate size range [44], [49], [50], [51].

Determining whether the scaling observed here reflects morphological or postural adaptation, size-dependent dynamics, or some combination of these thus remains an important problem for comparative locomotor biomechanics.

