## Supplementary information for "The allometry of ground reaction forces in *Atta vollenweideri* leaf-cutter ants"

### Sensitivity of peak forces to the filter cut-off frequency

To assess sensitivity to the filter cut-off frequency, we recalculated peak forces for the same foot contacts using a 10 Hz cut-off at each recording's native sampling rate. For each component, the paired comparison used contacts that passed the 7 Hz screening criterion. We recalculated the baseline offset over the same unloaded interval at each cut-off. Peaks obtained with the 7 Hz cut-off were lower by median within-contact differences of 1.14 µN for propulsive force, 0.96 µN for braking force, 1.34 µN for mediolateral force and 1.87 µN for vertical force. For comparison, the median peak forces at the 7 Hz cut-off were 16.68, 14.57, 18.41 and 75.43 µN, respectively.

### S1. The influence of walking speed on ant ground reaction forces

Walking speed was centred within each individual and expressed in units of 10 mm $s^{-1}$,

$$v'_{ij} = \frac{v_{ij} - \bar{v}_i}{10}. \tag{S1}$$

where $v_{ij}$ is the walking speed of observation $j$ from individual $i$, and $\bar{v}_i$ is the mean walking speed of individual $i$ across its retained contacts before component-specific screening.

Nested fixed-effect models were compared by likelihood-ratio tests under maximum likelihood, with coefficients and 95% confidence intervals for the retained models estimated by restricted maximum likelihood, as described in the main text. To assess sensitivity to speed adjustment, each retained model was also refitted without $v'_{ij}$ and the change in the mass exponent was recorded.

The likelihood-ratio tests reported in Table 1 of the main text each had two degrees of freedom. For the leg effect under a common mass slope, $\chi^2$ was 9.73, 12.60 and 9.83 for propulsive, braking and mediolateral force, respectively. For the mass-by-leg interaction, $\chi^2$ was 0.92, 5.70, 1.11 and 9.15 for propulsive, braking, mediolateral and vertical force, respectively.

Mean walking speed for the 14 workers, calculated from 167 retained contacts, showed no detectable relationship with body mass (Fig. S1; $b = 0.14$, 95% CI $[-0.20, 0.47]$, $p = 0.39$). The fitted braking peak decreased with increasing within-worker speed, although its 95% CI included a force ratio of one. The CIs also included one for the other three components (Table S1). Omitting speed changed the estimated force–mass scaling exponents by at most 0.032.

Table S1 | Sensitivity of ant peak-force estimates to walking speed. Force ratios are the multiplicative changes in peak force associated with a 10 mm $s^{-1}$ increase in walking speed. $|\Delta b|$ is the absolute change in the reported force-mass scaling exponent when speed is omitted. For the vertical force, the largest change among the three leg-specific exponents is shown.

| Force | Force ratio [95% CI] | $p_{\text{speed}}$ | $\lvert\Delta b\rvert$ |
| --- | --- | --- | --- |
| Propulsive | 0.88 [0.67, 1.15] | 0.354 | 0.032 |
| Braking | 0.78 [0.60, 1.01] | 0.061 | 0.019 |
| Mediolateral | 0.90 [0.75, 1.08] | 0.254 | 0.004 |
| Vertical | 0.99 [0.93, 1.06] | 0.801 | $< 0.001$ |

### S2. Comparative analysis

The comparative dataset contains peak vertical ground reaction forces (GRFs) exerted during level terrestrial locomotion. GRFs were pooled across speeds within each source unless noted otherwise in the accompanying provenance workbook (for justification, see below). To standardise limb number, we calculated an effective-biped force (see main text):

$$F_{\text{biped}} = \frac{L}{2}\,\overline{F}_{\text{limb}}, \tag{S2}$$

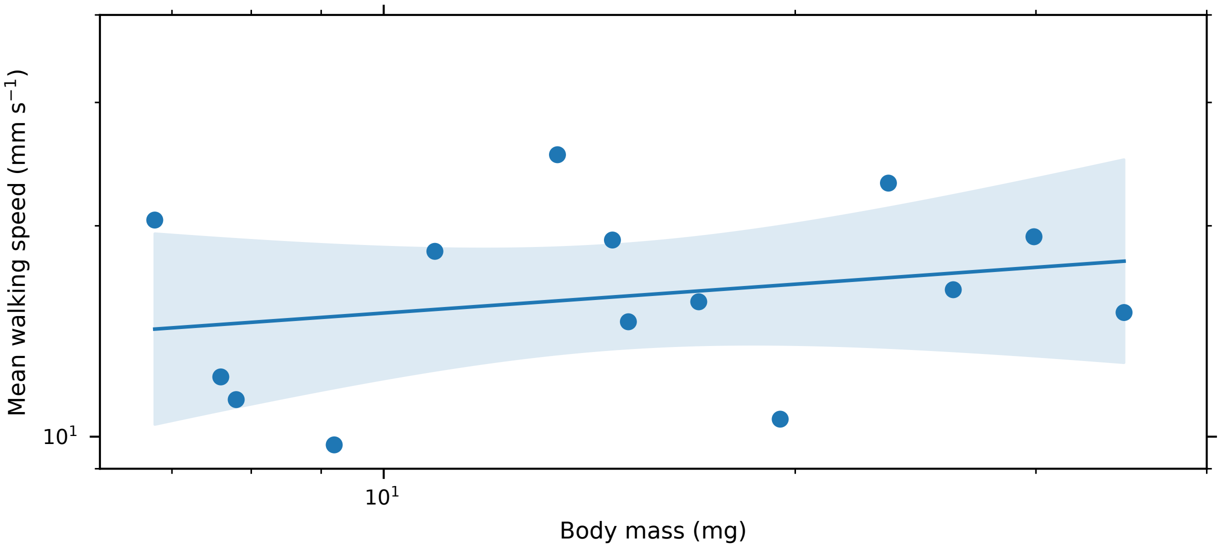


Figure S1 | Mean walking speed versus body mass for the 14 workers. Each point is the mean recorded speed for one worker. The line and shading show the log–log OLS fit and its 95% confidence interval. The fitted slope was $b = 0.14$ (95% CI $[-0.20, 0.47]$, $p = 0.39$).

where $L$ is the locomotor limb number and $\overline{F}_{\text{limb}}$ is the arithmetic mean of the representative limb-class peaks. Thus, the quadruped index is the sum of representative fore- and hindlimb peaks, and the hexapod index is the sum of representative fore-, mid- and hindlimb peaks. The resulting force is thus not necessarily the instantaneous whole-body peak: the component limb-class peaks may also derive from different trials, speeds or animals.

### S3. Worst-case bias from systematic differences in sampled speed

Let $x_i = \ln M_i$, $d_i = x_i - \bar{x}$, and let $s_i$ be the speed-associated change of $\ln F_i$. Here, $K$ denotes the maximum fold change in peak force attributable to speed at a given mass. For the bound below, we assume that the speed-associated shifts $s_i$ across the sampled species span an interval no wider than $\ln K$. The associated change in the OLS mass exponent is:

$$\Delta b = \frac{\sum_i d_i s_i}{\sum_i d_i^2}. \tag{S3}$$

Because $\sum_i d_i = 0$, adding a constant to all $s_i$ does not affect the slope, so the admissible interval satisfies $0 \leq s_i \leq \ln K$. The numerator is linear in $s_i$ and is therefore maximised by assigning $s_i = \ln K$ to every species with $d_i > 0$ and $s_i = 0$ to every species with $d_i < 0$. Hence,

$$|\Delta b|_{\max} = \ln K \, \frac{\sum_{d_i > 0} d_i}{\sum_i d_i^2}. \tag{S4}$$

For the mass distribution in the comparative sample considered here,

$$|\Delta b|_{\max} = 0.086 \ln K. \tag{S5}$$

Using $K = 4$ therefore gives $|\Delta b|_{\max} = 0.119$, a worst-case bound of the effect of systematic speed-related sampling bias on the ordinary log–log slope.

### Phylogeny and taxon reconciliation

Where TimeTree returned multiple subordinate taxa for a species, the exclusive within-species clade was reduced to a single tip while preserving distances to all other taxa; unresolved polytomies were retained.

Five taxa lacked a species-level TimeTree estimate and were represented by existing TimeTree terminals, and three nomenclatural reconciliations were necessary (Table S2). The analysis retained the study-species names throughout.

Table S2 | Taxonomic substitutions and name reconciliations used for the TimeTree phylogeny.

| Study taxon | TimeTree terminal | Treatment |
| --- | --- | --- |
| *Formica polyctena* | *Formica rufa* | congeneric proxy |
| *Varanus hamersleyensis* | *Varanus pilbarensis* | congeneric proxy |
| *Dromaius novaehollandiae* | Dromaiidae | family terminal |
| *Struthio camelus* | Struthionidae | family terminal |
| *Threskiornis molucca* | *Threskiornis* | genus terminal |
| *Cordylus warreni* | *Smaug warreni* | name reconciliation |
| *Coturnix chinensis* | *Excalfactoria chinensis* | name reconciliation |
| *Leiocephalus schreibersi* | *Leiocephalus schreibersii* | name reconciliation |
